# Function of encapsulated rat islets in sulfated and intermediate G alginate in diabetic immunocompetent and immunodeficient mice

**DOI:** 10.64898/2026.12.17.774789

**Authors:** Joachim S. Kjesbu, Abba E. Coron, Peter Rios, Sofia Ghani, Douglas Isa, Ira Joshi, Matthew Bochenek, Anne M. Rokstad, José Oberholzer, Berit L. Strand

**Affiliations:** NOBIPOL, Department of Biotechnology and Food Science, Norwegian University of Science and Technology, N-7491 Trondheim, Norway; Centre of Molecular Inflammation Research, Department of Clinical and Molecular Research, Norwegian University of Science and Technology, Trondheim, Norway; CellTrans Inc., Chicago, IL, USA; Department of Chemical Engineering, Massachusetts Institute of Technology, Cambridge, MA, USA; Centre for Obesity, Clinic of Surgery, St. Olav’s University Hospital, NO-7006 Trondheim, Norway; Department of Visceral and Transplant Surgery, University Hospital Zurich (USZ), Zurich, Switzerland; Charles O. Strickler Transplant Center. Division of Transplantation, Department of Surgery, University of Virginia, VA 22903, USA

## Abstract

Encapsulation of insulin-producing β-cells in alginate hydrogel beads may enable long-term glycemic control in patients with Type 1 diabetes (T1D), mitigating the need for immunosuppressive treatment. Here, we report ∼1 mm-sized beads with sulfated alginate (SA) or intermediate G alginate (IntG) restored glycemic control in both immunocompetent (C57BL/6J) and immunocompromised (nude) mice by providing sustained immunoprotection of encapsulated rat pancreatic islets. SA supported the transplanted islet function for the study duration of 120 days, shown through normalized blood glucose as well as normal serum C-peptide concentrations and glucose-responsive islets at the end of the study. IntG enabled glycemic control for up to 50 days in both mouse models. Precipitates of hydroxyapatite formed inside the beads likely caused the loss of islet function, therein requiring further studies on the long-term therapeutic efficacy of this bead type. Both alginate formulations elicited minimal pericapsular fibrotic overgrowth (PFO) responses in the PFO-responsive C57BL/6J mouse model and displayed high bead stability *in vivo* in the long term. In conclusion, the alginate beads presented herein are promising candidates for clinical applications such as encapsulated cell therapy for the treatment of T1D.

## 1. Introduction

Type 1 diabetes (T1D) is characterized by autoimmune destruction of insulin-producing β-cells that are a component of cell clusters known as pancreatic islets. Insulin production can be restored by transplantation of the whole pancreas or less invasively by isolated donor islets. However, islet transplants require immunosuppression to prevent graft rejection by the host immune system, which is accompanied with a heightened risk of infections and cancer. Immune isolation of the donor islets via encapsulation in alginate-based microspheres is shown to circumvent the need for immunosuppressive treatment [1]. Indeed, cell encapsulation in alginate hydrogel microspheres has been shown to protect transplanted grafts in various animal models [2-5], and several clinical trials have demonstrated that implantation of alginate-encapsulated islets is safe [6-9]. However, pericapsular fibrotic overgrowth (PFO) responses toward alginate hydrogel spheres represent a major limitation to clinical success [5, 8, 10]. The foreign body response results in a fibrous layer enclosing the beads that limit diffusion and cell function [5, 10]. Successful mitigation of PFO on alginate beads (without polycation coating) has been demonstrated using larger beads up to 2.5 mm [11] or by using various chemically modified alginates with zwitterionic [12, 13], triazole-containing [5, 14] or sulfate groups [15, 16]. Furthermore, low PFO responses have been shown for beads composed of alginates of low to intermediate G content [15, 17-19].

Alginates are linear polysaccharides commercially produced from kelp, composed of (1,4)-linked β-**D**-mannuronic acid (M) and α-**L**-guluronic acid (G) residues. The biopolymer varies in its total content and distribution of M and G, arranged in repeating units of G (G-blocks) and M (M-blocks) or alternating M and G (MG-blocks). Cell encapsulation at physiological conditions is performed by the crosslinking of alginate with divalent cations (Ca^2+^, Ba^2+^, Sr^2+^), preserving cell viability and function. Alginate is a non-toxic polymer that is generally regarded as biocompatible. This also extends to alginate hydrogels, which induce minimal activation of complement, coagulation, and leukocytes in human whole blood [20]. However, alginate beads with high G content have been shown to promote PFO in humans [9], non-human primates [5], and PFO-responsive C57BL/6J mice [11, 15, 18].

Sulfated alginates made by chemical sulfation of alginate have properties resembling heparin/heparan sulfate, exhibiting anti-inflammatory properties and binding of growth factors [21, 22]. Sulfated alginate used as a coating on poly-**L**-lysine has been shown to bind factor H and dampen cytokine responses [23] as well as mitigate PFO in NMRI mice [24]. We recently reported that alginate microbeads with sulfated alginate or intermediate G alginate showed minimal PFO in C57BL/6JRj mice and lower fibrin(ogen) deposition compared to high G alginate microbeads, as well as exhibiting low inflammatory responses in a human whole blood assay [15]. Extensive mitigation of PFO in C57BL/6J mice has also been demonstrated for encapsulated human induced pluripotent stem cell (hPSC)-derived hepatocytes for microbeads containing sulfated alginate compared to high G alginate alone [16]. Furthermore, we have shown that microbeads with sulfated alginate bind complement and coagulation inhibitors as well as specific heparin-binding proteins with potential anti-fibrotic effects [25]. Here, we expand upon our previous research by investigating the function of rat islets in large-sized (∼1 mm) beads with sulfated alginate or intermediate G alginate in immunocompromised nude mice and immunocompetent C57BL/6J mice. The stability of the alginate beads was ensured by crosslinking with a combination of calcium and barium ions, as shown previously [15, 26]. Sustained islet function and normoglycemia were obtained for up to 120 days, demonstrating maintenance of islet function with the hydrogel materials and the immunoisolating properties of the alginate beads.

## 2. Materials and methods

### 2.1 Alginates and sulfation of alginate

Ultra-pure (UP) alginates were obtained from Novamatrix (Sandvika, Norway), including low viscosity high G (UP-LVG), medium viscosity high G (UP-MVG), and low viscosity high M (UP-MVG) alginates. The chemical composition was determined by ^1^H-NMR [27, 28] and the weight average molecular weight (Mw) by SEC MALLS [29], which are provided in **Table 1**. UP-MVG alginate served as the substrate for sulfation of alginate. Sulfation was performed using a previously described method [22]. In brief, alginate was suspended in formamide (Merck, Whitehouse Station, NJ, USA) to a concentration of 2.5% (w/v), and chlorosulfonic acid (Sigma-Aldrich, St. Louis, MO, USA) was added dropwise to a concentration of 2.91% (v/v). The reaction mixture was heated to 60 °C for 2.5 h. The degree of substitution (O-sulfation) for two preparations of sulfated alginate was estimated to be 0.76 and 0.83 [22] and the Mw to 149 and 162 kDa [30], respectively. Sulfated alginate was purified using a Millistak+® CR40 activated carbon filter provided by Millipore (Billerica, MA, USA).

**Table 1.** Chemical compositions are given as fractions of G (F_G_) and M (F_M_), duplets (F_GG_, F_MM_, F_MG/GM_) and triplets (F_GGM/MGG_, F_MGM_, F_GGG_) and estimates of G-block length (N_G>1_) and weight average molecular weights (Mw) of alginates.

| **Alginate** | **F<sub>G</sub>** | **F<sub>M</sub>** | **F<sub>GG</sub>** | **F<sub>MM</sub>** | **F<sub>MG/GM</sub>** | **F<sub>GGM/MGG</sub>** | **F<sub>MGM</sub>** | **F<sub>GGG</sub>** | **N<sub>G > 1</sub>** | **Mw (kDa)** |
|---|---|---|---|---|---|---|---|---|---|---|
| UP-LVG | 0.68 | 0.32 | 0.57 | 0.21 | 0.11 | 0.04 | 0.07 | 0.53 | 16 | 237 |
| UP-MVG | 0.66 | 0.34 | 0.55 | 0.22 | 0.12 | 0.05 | 0.09 | 0.50 | 13 | 235 |
| UP-LVM | 0.47 | 0.53 | 0.29 | 0.34 | 0.18 | 0.06 | 0.14 | 0.23 | 5 | 235 |
| UP-LVM | 0.46 | 0.54 | 0.28 | 0.37 | 0.18 | 0.05 | 0.14 | 0.23 | 6 | 225 |

### 2.2 Preparation of alginate beads

Sterile solutions were prepared in cell culture grade water (GE Healthcare, Chicago, IL, USA). Alginates were dissolved to 1.8% (w/v) in 0.3 M mannitol (Sigma-Aldrich, St. Louis, MO, USA) and 10 mM HEPES (Corning Inc., Corning, NY, USA) at pH 7.2-7.4. Alginate beads of approximately 0.9-1.1 mm were produced under sterile conditions using an electrostatic droplet generator (Gamma High Voltage, Ormond Beach, FL, USA) operated at 5.5-6.5 kV. Alginate solutions were supplied to the droplet generator using a 10 mL syringe fitted in a syringe pump (Harvard Apparatus, Holliston, MA, USA), with a flow rate of 8.4 mL/h. The alginate solutions were extruded through a 0.6 mm nozzle (Nisco Engineering AG, Zürich, Switzerland) or a 20 gauge Luer-stub adapter (Becton, Dickinson and Company, Franklin Lakes, NJ, USA). Alginate droplets were gelled in 50 mM CaCl_2_ (Sigma-Aldrich, St. Louis, MO, USA) and 1 mM BaCl_2_ (MilliporeSigma, Burlington, MA, USA), with 140 mM mannitol and 10 mM HEPES, pH 7.2-7.4. Alginate beads were gelled for 5 min, timed after production ceased. Beads were rinsed twice in 40 mL 0.9% NaCl (Sigma-Aldrich, St. Louis, MO, USA), 2 mM CaCl_2,_ and 10 mM HEPES at pH 7.3-7.4, aliquoted into samples of 0.5 mL and stored at 4 °C. Bead diameters (*n* = 30) were determined pre-implantation, and post-explantation from all mice, by light microscopy (Leica MZ10F; Leica Microsystems GmbH, Wetzlar, Germany) with software Leica Application suite V.4.9. Endotoxin concentrations in the washing solutions used to produce beads (without and with rat islets) were measured using an Endosafe PTS (Charles River Laboratories, Wilmington, MA, USA) with an upper approval limit of 5 EU/Kg/hr. Microbial detection for aerobic and anaerobic bacteria was performed using a BacT/ALERT 3D system (bioMérieux SA, Marcy-l’Étoile, France) with an acceptance criterion of no detectable microorganisms. **Table 2** provides the alginate materials and concentrations of the beads produced herein, including beads of high G alginate (HiG), intermediate G alginate (IntG), and high G alginate mixed with sulfated alginate (SA). The production of empty alginate beads was conducted in three separate runs for all three bead types with negligible batch-to-batch variations. Two different batches of IntG and SA materials (see section 2.1) were used to ensure that the bead design was robust and reproducible. Given the comparable results, the data for each bead type were merged.

**Table 2.**
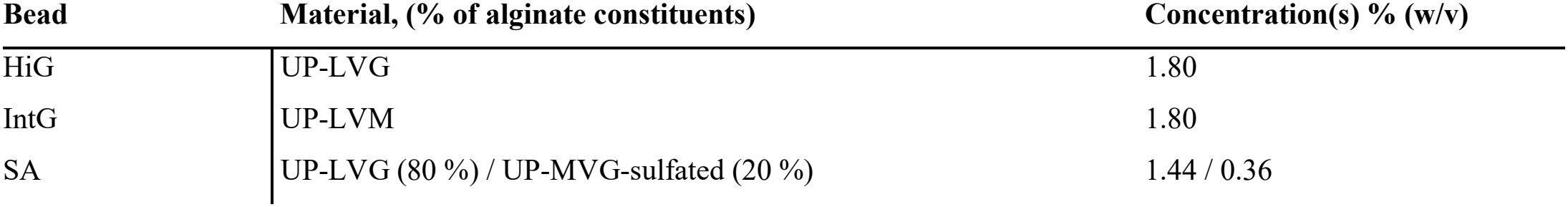
Alginate materials and concentrations used to produce hydrogel beads. SA beads were produced as a mixture of unmodified alginate and sulfated alginate.

| **Bead** | **Material, (% of alginate constituents)** | **Concentration(s) % (w/v)** |
|---|---|---|
| HiG | UP-LVG | 1.80 |
| IntG | UP-LVM | 1.80 |
| SA | UP-LVG (80 %) / UP-MVG-sulfated (20 %) | 1.44 / 0.36 |

### 2.3 Encapsulation of rat pancreatic islets

Rat pancreatic islets were obtained from the Joslin Diabetes Center Islet Isolation Core (Boston, MA, USA). All solutions were tempered to 37 °C, and alginates were solved to 2.0% (w/v) to allow for a final concentration of 1.8% (w/v) after mixing with cell suspensions. Islets were suspended in culture media (RPMI 1640 GlutaMAX^™^, Thermo Fischer Scientific, Waltham, MA, USA) and mixed gently in syringes to final concentrations of 750-928 islets/mL in 1.8% (w/v) alginate. Beads with encapsulated islets were prepared as described in section 2.2 and cultured in 12-15 mL media (RPMI 1640 Glutamax^™^) at 37 °C and 5 % CO_2_ for 24 hours.

### 2.4 Mice, surgical procedures, induction of diabetes, and animal care

Inbred immunocompetent mice (C57BL/6J) were acquired from The Jackson Laboratory (Bar Harbor, ME, USA), and inbred immunocompromised (nude) mice were acquired from Envigo (Indianapolis, IN, USA). Mice were male and aged approximately 8-14 weeks at the timepoint of implantation. To study the function of encapsulated islets, diabetes was induced in mice by injecting 200 mg/kg of streptozotocin (Sigma Aldrich, St. Louis, MO) in the intraperitoneal cavity 3 days prior to transplantation. The diabetic condition was confirmed with 2 consecutive days of hyperglycemic blood glucose levels of 300 mg/dL or greater. Diabetic mice received encapsulated grafts of approximately 413-464 islets per mouse. The study design for evaluating encapsulated islet function in mice is outlined in **Table 3**. Implantation of beads and encapsulated islets were implanted in mice using isoflurane (Patterson Veterinary Supply, Inc., Devens, MA, USA) as an aesthetic with an induction dose of 4-5% and a maintenance dose of 2%. The lower abdomen of mice were shaved and disinfected with betadine followed by 70% ethanol. An incision was made through the skin and peritoneum in the lower abdomen. Beads suspended in 1.5 mL of 0.9% NaCl, 2 mM CaCl_2_ and 10 mM HEPES (pH 7.2-7.4) were transferred with a Pasteur pipette. The beads were explanted by intraperitoneal lavage with approximately 50 mL 0.9% NaCl, 2 mM or 10 mM CaCl_2_ and 10 mM HEPES (pH 7.2-7.4). Following the lavage of beads, necropsies were performed, and images were captured of the intraperitoneal space. Surgical procedures and post-operative care were carried out in compliance with approved protocols from the University of Illinois-Chicago (UIC) Institutional Animal Care and Use Committee (IACUC).

**Table 3.**
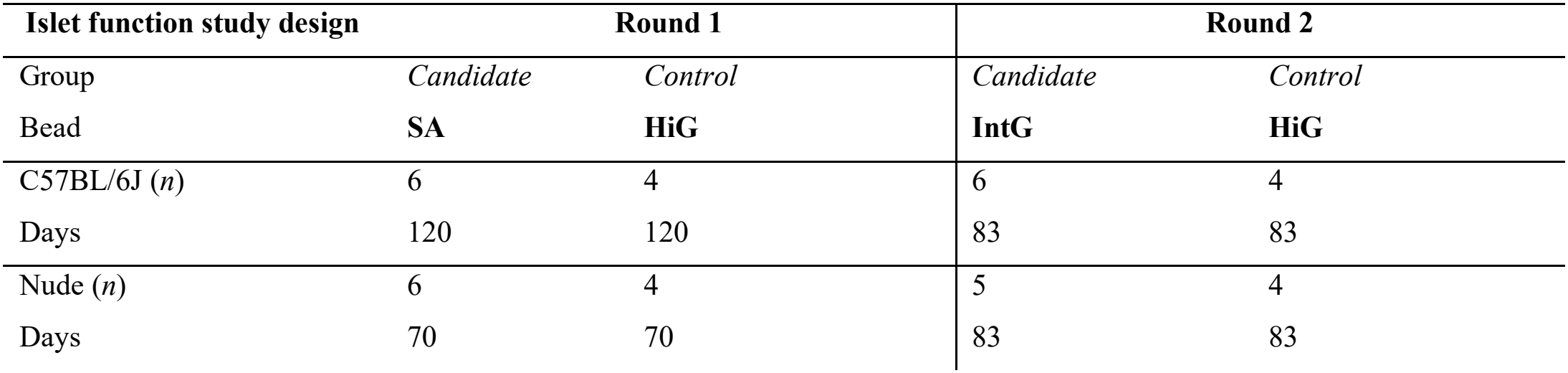
Overview of *in vivo* studies on the function of encapsulated rat islets transplanted into diabetic C57BL/6J and nude mice. Islet encapsulation was performed in two rounds for candidate beads SA and IntG, using HiG as a control.

| **Islet function study design** | **Round 1** |  | **Round 2** |  |
|---|---|---|---|---|
| Group | *Candidate* | *Control* | *Candidate* | *Control* |
| Bead | **SA** | **HiG** | **IntG** | **HiG** |
| C57BL/6J (*n*) | 6 | 4 | 6 | 4 |
| Days | 120 | 120 | 83 | 83 |
| Nude (*n*) | 6 | 4 | 5 | 4 |
| Days | 70 | 70 | 83 | 83 |

### 2.5 Measurements of pericapsular fibrotic overgrowth (PFO) and bead recovery estimates

PFO was quantified for explanted alginate beads using a bright-field 3D spheroid imaging system (Cell3iMager Neo CC-3000, Dainippon Screen Mfg. Co., Ltd., Kyoto, Japan). PFO on each bead type was estimated by grading individual beads (*n* = 100 per mouse) with respect to cell coverage using intervals of 0-25%, 25-50%, 50-75% to 75-100%. Results are presented as averages in pie charts as previously described [5, 15]. PFO scores above 25% are summarized as a total PFO score (%) in the results section. For recovery estimations, initial volumes of implanted beads were recorded after bead sedimentation in 15 mL centrifuge tubes and similarly upon retrieval from the mice. Bead diameters were recorded before and after implantation (see section 2.2), but changes in bead diameters were not accounted for with respect to volume effects on retrieval.

### 2.6 Islet function: glucose measurements, viability, serum C-peptide, oral glucose tolerance testing (OGTT), insulin secretion (GSIS)

For mice transplanted with encapsulated islets, blood glucose measurements were performed with a glucometer (Accu-Chek Nano, F. Hoffmann-La Roche AG, Basel, Switzerland). A blood glucose concentration of 250 mg/dL was used as a threshold for hyperglycemia post-transplant [31, 32]. Oral glucose tolerance testing was administered to fasted mice (17-18 hours) with 20% (w/v) glucose at 3g/kg (body mass) one day prior to the termination of *in vivo* experiments. Assessment of viability was performed on encapsulated rat islets (*n* = 50) pre-implant and post-explant. Islets were stained for a live/dead assessment and visualized by fluorescence microscopy (Leica MZ10F microscope) using fluorescein diacetate (FDA) and propidium iodide (PI) for live and dead cells, respectively. Rat C-peptide was measured in mouse sera at the termination of the experiment by ELISA (Mercodia AB, Uppsala, Sweden, lot no: 30453 C-peptide). Encapsulated rat islets were evaluated for glucose stimulated insulin secretion (GSIS), pre-transplant and upon retrieval from mice. Beads with rat islets were incubated in glucose solutions (low, 2 mM; high 20 mM) for 1 hour and rat islet insulin concentration was evaluated by ELISA (Mercodia AB, Uppsala, Sweden, lot no: 31373 Insulin).

## 3. Results

### 3.1 Evaluation of PFO for empty and islet-containing alginate beads

SA, IntG, and HiG beads were evaluated with respect to PFO after implantation into immunocompetent C57BL/6J and immunocompromised nude mice (**Figure 1**). The HiG bead is prone to PFO [5, 15, 16, 18] and was included as a control. PFO was assessed for empty alginate beads (SA, IntG, HiG) after 14 days and 56 days post-implantation in naïve C57BL/6J mice (**Figure 1A**). The degree of PFO on HiG was highly variable between the mice, ranging between 1% and 87% PFO. Nevertheless, most mice implanted with HiG exhibited notable PFO with an average of 29 ± 28% and 13 ± 8% PFO after 14 days and 56 days, respectively. In parallel, SA and IntG consistently showed low levels of PFO, with SA showing 3 ± 4% after 14 days and 1 ± 2% after 56 days and IntG 2 ± 3% for both time points.

**Figure 1.**
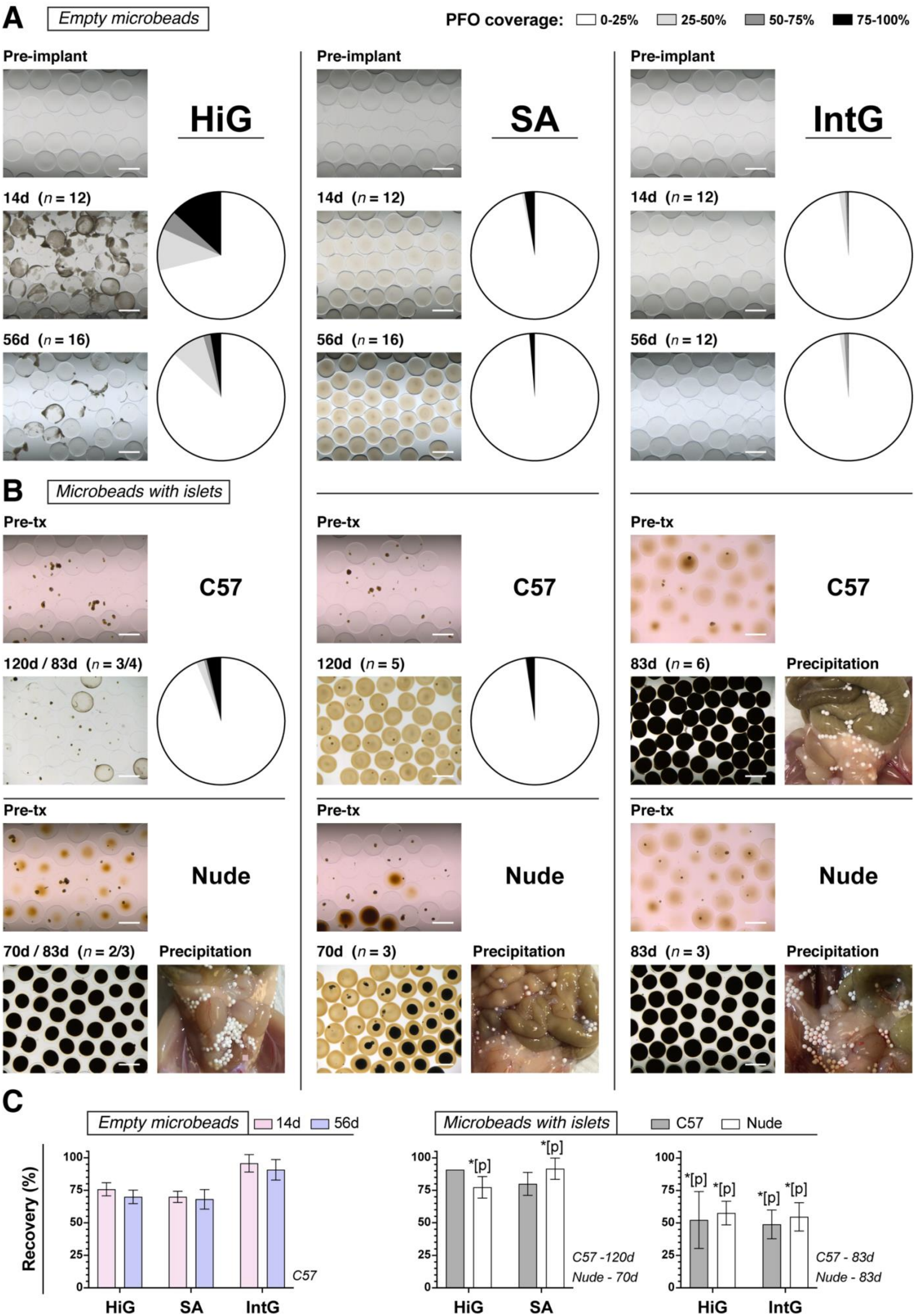
Pericapsular fibrotic overgrowth (PFO) and recovery of empty and cell-containing large-sized alginate beads (HiG, SA, IntG) explanted from the intraperitoneal cavity of C57BL/6J and nude mice. (**A**) PFO assessments of empty beads explanted from naïve C57BL/6J mice and (**B**) rat islet-containing beads after transplantation (tx) into streptozotocin-induced diabetic mice (C57BL/6J and nude). Retrieval time points in days (d) and the number of mice per condition (*n*) are outlined in the figure. Scale bars: 1 mm. Pie charts depict the average PFO coverage on the beads, with pie sections representing the average percentage of beads in each interval: white sections depict minimal PFO on beads (< 25% PFO), and gray to black sections depict more pronounced levels of PFO on the beads (> 25% PFO). PFO on beads containing white precipitates could not be quantified (*necropsy images included*). (**C**) Recovered percentage of beads, given as the mean ± SD. *[p] indicates beads with precipitates.

Rat pancreatic islets were encapsulated in alginate beads (SA, IntG, HiG) and transplanted into STZ-induced diabetic C57BL/6J and nude mice (**Figure 1B**). Unfavorably, in several instances, islet encapsulation led to the formation of translucent beads after incubation in culture medium pre-transplant, with affected beads appearing white and opaque upon explant. This was later confirmed to be precipitates of the calcium phosphate mineral hydroxyapatite (HAp) by X-ray diffraction (XRD) induced by high concentrations of phosphates in the culture media mineralizing with calcium in the hydrogels (data not shown). HAp formation occurred in IntG and HiG groups implanted into the C57BL/6J mice (retrieval after 83 days) and all nude mice experiments. Due to the opacity of the white precipitate, PFO evaluation by light microscopy could not be accurately assessed for these beads (see **Figure 1B** for representative images). PFO was assessed for islet-containing SA and HiG after 120 days in C57BL/6J mice, displaying 2 ± 3% and 6 ± 1% PFO, respectively. The recovered volumes of beads were quantified and compared to the transplanted volumes (**Figure 1C**). The size (diameters) of the beads, both empty and with islets, were recorded prior to implantation and post-explantation (Supplementary **Tables S1-S2**), showing a slight diameter reduction for all beads. Overall, most beads were floating freely in the intraperitoneal space of the mice, with the recovery of empty beads being around 70% for HiG and SA and above 90% for IntG. Estimates were similar for beads containing islets, albeit somewhat lower (about 50%) in the second round of encapsulation (see **Table 3**). In the latter, greater fractions of beads were observed left adherent in tissues. However, recovery was likely underestimated due to considerable bead shrinkage (**Table S2**), possibly owing to higher calcium concentrations (10 mM vs. 2 mM) used in the explantation lavage for this group.

### 3.2 Function of rat pancreatic islets encapsulated in alginate beads SA, IntG, and HiG

Encapsulated rat pancreatic islets in SA, IntG and HiG alginate beads were transplanted into STZ-induced diabetic C57BL/6J and nude mice to restore glycemic control (**Figure 2 and Figure 3**). In the first part of the study, islets were encapsulated in SA and HiG, maintaining normoglycemia in diabetic C57BL/6J and nude mice for the duration of the experiments at 120 days and 70 days, respectively (**Figure 2A-B**). Bodyweights of the C57BL/6J mice were maintained throughout the experiment, while the nude mice exhibited some weight loss, especially for the SA group. Both groups exhibited high islet viabilities prior to transplantation (99 ± 3%) and after 120 days in C57BL/6J mice (SA: 89 ± 22%, HiG: 97 ± 12%) (**Figure 2C)**. The viability of encapsulated islets in SA and HiG explanted from nude mice, including other microscopy-based analyses, could not be assessed due to precipitates in the beads. For beads without precipitates, the encapsulated rat islets were visualized by the zinc-chelating agent dithizone (**Figure 2D**), showing selective, positive staining for pancreatic beta cells before transplantation and after retrieval from the C57BL/6J mice. Measured C-peptide concentrations in serum (**Figure 2E**) indicated functional islet grafts in SA and HiG for both C57BL/6J (at 120 days) and nude mice (at 70 days). The C-peptide levels were on average higher for the SA group (833 ± 432 pmol/L [C57BL/6J], 466 ± 67 pmol/L [nude]), albeit with large variations in the C57BL/6J mice, compared to the HiG group (648 ± 117 pmol/L [C57BL/6J], 326 ± 109 pmol/L [nude]). An oral glucose tolerance test (OGTT) was employed to assess the glucose responsiveness of the encapsulated islets in the mice (**Figure 2F**). In C57BL/6J mice, the glucose responses of SA and HiG groups after 119 days were similar to that of healthy C57BL/6J mice (control), although with large variations between the mice (especially for SA). Peak blood glucose levels were reached at 30 min with 403 ± 44 mg/dL for SA, 296 ± 66 mg/dL for HiG and 345 ± 20 mg/dL for control mice. On average, normoglycemia (using a threshold of 250 mg/dL) was achieved at 60 min for all groups. The blood glucose levels fell to lower concentrations for both SA (33 ± 13 mg/dL) and HiG (40 ± 4 mg/dL) compared to the control (157 ± 7 mg/dL) after 135 min. In nude mice, the glucose response of SA and HiG groups at 69 days (beads with precipitates) displayed slower kinetics compared to C57BL/6J mice. This applied to the rise in blood glucose following glucose administration (SA and HiG) and blood glucose normalization (SA), as seen from the shift towards the right in the OGTT curves (**Figure 2F**). On average, peak blood glucose levels were reached at 60 min for SA (333 ± 116 mg/dL) and at 45 min for HiG (316 ± 45 mg/dL), and normoglycemia was reached at 105 min and 75 min, respectively. All individual OGTT measurements are provided in Supplementary **Figure S1**. Glucose stimulated insulin secretion (GSIS) of encapsulated rat islets was measured prior to transplantation and upon retrieval from C57BL/6J and nude mice (Supplementary **Table S3**). The SA group showed slightly lower insulin secretion for both high and low glucose compared to HiG before transplantation. Overall, the retrieved encapsulated islets (C57BL/6J and nude mice) showed a notable reduction in insulin secretion for SA and HiG groups. Secreted insulin at low glucose concentration was predominantly below the threshold for detection. Nevertheless, insulin secretion at high glucose concentration was higher for SA-encapsulated islets retrieved from C57BL/6J mice after 120 days compared to the HiG group. Similar insulin secretion was observed for the SA and HiG groups retrieved from nude mice after 70 days.

**Figure 2.**
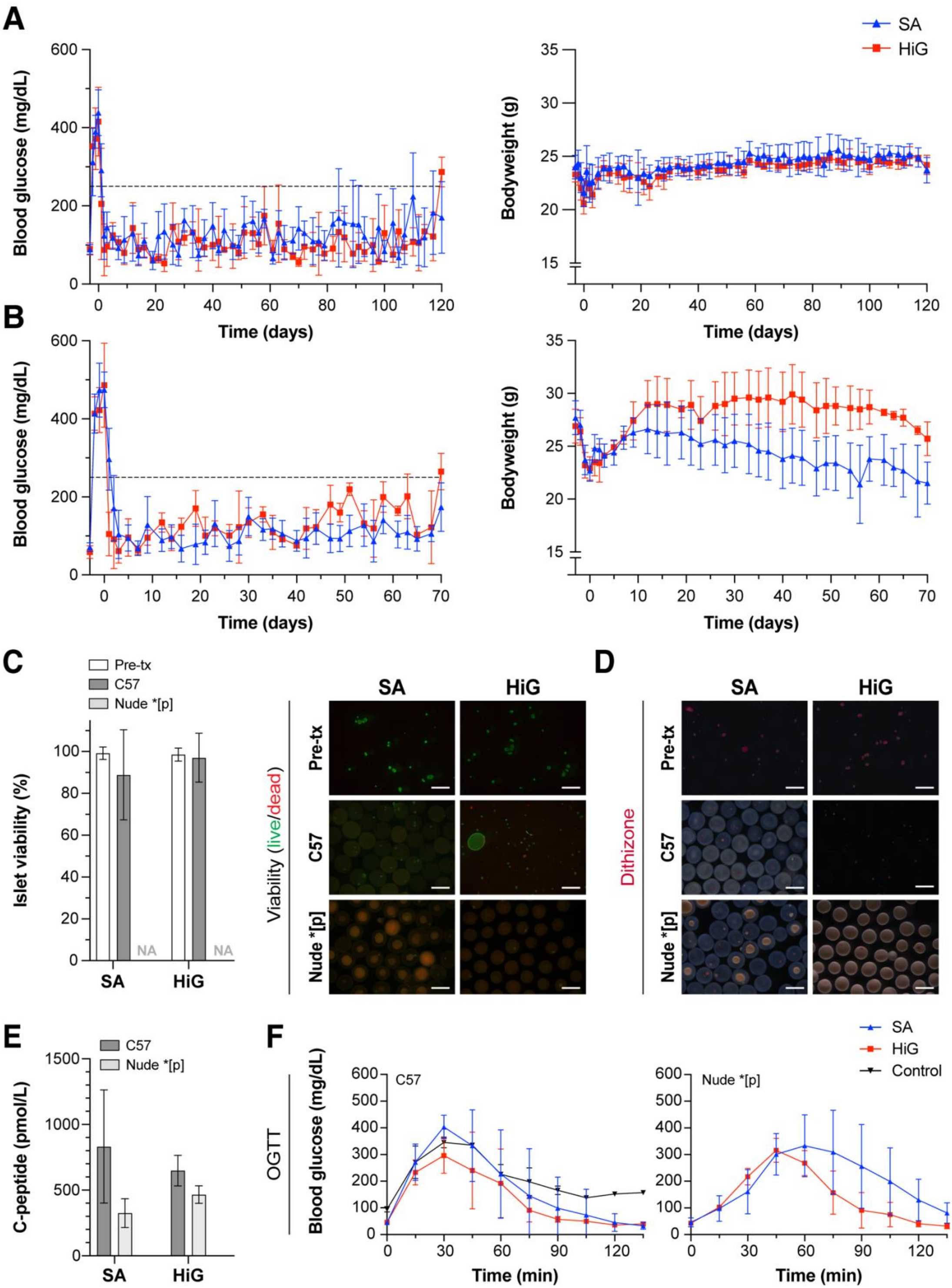
Diabetic correction in streptozotocin (STZ)-treated mice by rat pancreatic islets encapsulated in large-sized alginate beads SA and HiG. Encapsulated islets (413-464 IEs per mouse) were transplanted into the peritoneal cavity of immunocompetent C57BL/6J mice (SA: *n* = 5-6^*^, HiG: *n* = 3-4^*^) with retrieval at 120 days and immunocompromised nude mice (SA: *n* = 3-6^*^, HiG: *n* = 2-4^*^) with retrieval at 70 days. Averaged blood glucose concentrations and body weights for STZ-induced diabetic (**A**) C57BL/6J and (**B**) nude mice. Hyperglycemic values are indicated above the dotted line; 250 mg/dL. (**C**) The viability of encapsulated rat islets (*n* = 50, per bead type) was assessed using a live/dead viability assay, and (**D**) pancreatic rat islets were visualized by dithizone staining, pre-transplant (-tx) and upon retrieval. Scale bars: 1 mm. (**E**) Serum C-peptide concentrations were measured for C57BL/6J mice (120 days; SA: *n* = 5, HiG: *n* = 3) and for nude mice (70 days; SA: *n* = 3, HiG: *n* = 2). (**F**) Oral glucose tolerance test (OGTT) of diabetic mice with encapsulated rat islets: C57BL/6J (119 days; SA: *n* = 5, HiG: *n* = 3) and nude (69 days; SA: *n* = 4, HiG: *n* = 2), with naïve C57BL/6J mice as control (*n* = 3). *[p] indicates beads with precipitates. All beads explanted from nude mice contained precipitates; islet viability could therefore not be quantified for this group. ^*^Mice deceased in group C57BL/6J (SA = day 23; HiG = day 5) and nude (SA = day 61, 65, 69; HiG = day 1, 3).

**Figure 3.**
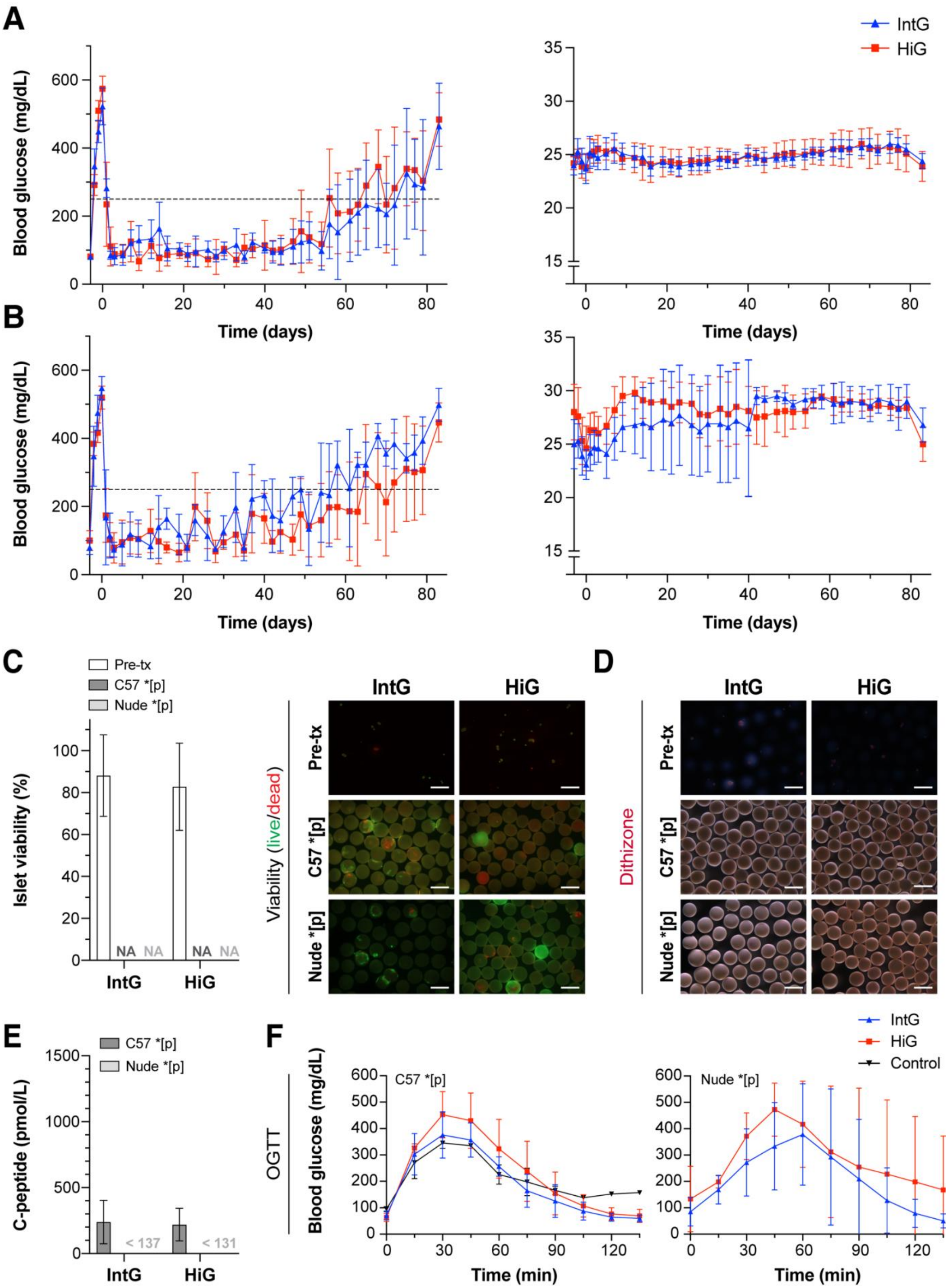
Diabetic correction (∼50 days) in streptozotocin (STZ)-treated mice by rat pancreatic islets encapsulated in large-sized alginate beads IntG and HiG. Precipitates were present in all beads, which could be the cause of failed blood glucose control after 50 days. Encapsulated rat islets (436-450 IEs per mouse) were transplanted into the peritoneal cavity of immunocompetent C57BL/6J mice (IntG: *n* = 6, HiG: *n* = 4) and immunocompromised nude mice (IntG: *n* = 3-5^*^, HiG: *n* = 3-4^*^) with retrieval at 83 days. Averaged blood glucose concentrations and body weights for STZ-induced diabetic (**A**) C57BL/6J and (**B**) nude mice. Hyperglycemic values are indicated above the dotted line; 250 mg/dL. (**C**) The viability of encapsulated rat islets (*n* = 50, per bead type) was assessed using a live/dead viability assay, and (**D**) pancreatic rat islets were visualized by dithizone staining pre-transplantation (-tx). These assessments failed due to precipitates enclosing the islet grafts (*images included*). Scale bars: 1 mm. (**E**) Serum C-peptide concentrations were measured 83 days post-tx for C57BL/6J (IntG: *n* = 6, HiG: *n* = 4) and nude (IntG: *n* = 3, HiG: *n* = 3) mice. (**F**) Oral glucose tolerance test (OGTT) of diabetic mice with encapsulated rat islets 82 days post-tx: C57BL/6J (IntG: *n* = 6, HiG: *n* = 4) and nude (IntG: *n* = 3, HiG: *n* = 3) mice, with naïve C57BL/6J mice as control (*n* = 3). *[p] indicates beads with precipitates. ^*^Nude mice deceased: IntG = day 19, 42; HiG = day 63.

In the second part of the study, rat islets were encapsulated in IntG and HiG beads, where both groups maintained normoglycemia for ∼50 days in diabetic C57BL/6J and nude mice (**Figure 3A-B**). The mice maintained their bodyweights throughout the experiment, albeit large variations between the nude mice were seen. This was especially pronounced for the IntG group up to 40 days, wherein one mouse exhibiting health issues (euthanized at day 40) is largely responsible for the lower mean bodyweight and large variation. Upon retrieval at 83 days post-transplantation, all the beads were found to contain white precipitates, possibly confounding the outcome with respect to islet functionality as well as making visual assessments challenging. Live/dead staining of encapsulated islets in IntG and HiG was performed before transplantation (**Figure 3C**), revealing viabilities with large variations for both IntG (88 ± 19%) and HiG groups (83 ± 21%). These initial islet viabilities were markedly lower than the SA/HiG groups in the first part of the study. Furthermore, dithizone-treated encapsulated islets showed faint staining of the pancreatic beta cells before transplantation (**Figure 3D**). Although the viability of the retrieved encapsulated islets could not be assessed, nor quantification of PFO, the live/dead staining did reveal some degree of cellular deposition on the IntG beads and, as expected, on the HiG beads. Measured serum C-peptide concentrations at 83 days post-transplantation (**Figure 3E**) indicated functioning islet grafts in the C57BL/6J mice (IntG: 239 ± 165 pmol/L, HiG: 219 ± 124 pmol/L). However, the concentrations were lower compared to the first set of transplants. Low C-peptide levels were found for the nude mice (IntG: < 137 pmol/L, HiG: < 131 pmol/L). A serum C-peptide concentration of 170 pmol/L has been suggested as a threshold for functional human islet grafts [9, 33]. Surprisingly, OGTT revealed that the glucose responsiveness of the encapsulated islets after 82 days in C57BL/6J mice was comparable to that of the healthy C57BL/6J control mice (**Figure 3F**). Peak blood glucose levels were reached at 30 min for IntG (376 ± 87 mg/dL) and HiG groups (452 ± 88 mg/dL), as observed for the control mice (345 ± 20 mg/dL). However, normoglycemia was on average achieved later for IntG and HiG groups (75 min) than for the control group (60 min). Similar to the SA/HiG groups, the blood glucose levels fell to lower concentrations for IntG (60 ± 12 mg/dL) and HiG groups (69 ± 25 mg/dL) compared to the control after 135 min (157 ± 7 mg/dL). In nude mice, the OGTT responses of IntG and HiG groups at 82 days exhibited marked variations within each group, displaying slower kinetics in the initial rise in blood glucose and blood glucose normalization compared to the C57BL/6J mice. On average, peak blood glucose levels were reached at 60 min for IntG (378 ± 192 mg/dL) and at 45 min for HiG (473 ± 100 mg/dL), and normoglycemia was reached at 90 min and 105 min, respectively (see Supplementary **Figure S1** for individual measurements). The GSIS (Supplementary **Table S3**) of encapsulated rat islets before transplantation showed lower insulin secretion for the IntG group at both low and high glucose conditions compared to the HiG group. After retrieval from C57BL/6J and nude mice, the secreted insulin levels from the encapsulated islets were markedly reduced at low and high glucose conditions for IntG and HiG groups, indicating low-functioning islets.

## 4. Discussion

In the current work, we demonstrate that alginate beads with sulfated alginate or intermediate G alginate are biocompatible, maintain encapsulated islet function, and protect against graft rejection in mice. We strengthen our previous findings [15], showing that these materials provide stable beads with minimal PFO in the PFO-responsive C57BL/6J mouse model. Thus, the alginate formulations herein show promise for use in encapsulated cell therapy for T1D.

The encapsulated rat islets displayed good function post-transplant in the sulfated alginate beads, which was also the case for the beads of high G alginate. This was seen by the 1) normalization of blood sugar in immune-compromised (nude) mice, 2) normalization of blood sugar in the immunocompetent (C57BL/6J) mice, 3) OGTT demonstrating the graft’s functional response to a glucose load, 4) high viability of islets in explanted beads, and 5) detectable C-peptide levels in serum at study termination confirming long-term graft function. The sulfated alginate has been shown to bind various growth factors [21, 22], sequester cytokines [34], and bind inhibitors of the complement and coagulation systems that have been linked to its anti-fibrotic effect [35]. It could be speculated whether an increased entrapment/adsorption of proteins by sulfated alginate would lead to lower function of the encapsulated cells due to restricted transport of essential nutrients to the cells and export of products such as insulin and C-peptide out of the beads. Here, we show that the strong protein interactions of sulfated alginate do not limit the function of encapsulated islets, as the islets respond similarly to those encapsulated in beads without sulfated alginate. Recently, encapsulation of hPSC-derived hepatocytes showed slightly improved cell function *in vitro*, with higher albumin secretion in sulfated alginate microbeads compared to high G alginate microbeads [16]. Improved function and viability have also been reported for islets encapsulated in alginate beads containing the highly sulfated and branched seaweed-polysaccharide fucoidan [36], thus suggesting that sulfated polysaccharides may provide a favorable microenvironment for encapsulated cells.

In the current study, both the sulfated alginate beads and high G alginate beads maintained the immune-barrier function by protecting the rat islets against rejection, as evidenced by normoglycemia for 120 days in the C57BL/6J mice. Protective immune-barrier function for alginate beads has previously been shown for alginate beads with high G and intermediate G content for both allo- and xenografts [2-4, 17, 37]. The open network of the alginate hydrogels allows rapid diffusion of small molecules like glucose and oxygen [38] yet permits the passage of some immune-related molecules such as cytokines and immunoglobulins [26, 39]. Previously, similar permeability to FITC-dextrans has been reported for microbeads of high G alginate and microbeads containing sulfated alginate [16]. On the other hand, the sulfated alginate may still influence the diffusion of immune molecules due to the strong affinity for proteins, as discussed above [21-23, 35]. Here, the similar function of islets in sulfated alginate beads and high G alginate beads may reflect an immune barrier that acts primarily against cell-to-cell contact rather than by permselectivity to proteins, which may have detrimental effects on islet function [40].

In this study, the alginate beads with sulfated alginate were largely PFO-free, as seen upon explantation from C57BL/6J mice. We have previously demonstrated reduced PFO for smaller beads (∼0.5 mm) of the same formulation [15, 16]. Here, reduced PFO on the beads with high G alginate can be ascribed to the larger bead size (∼1 mm) since larger beads exhibit delayed and lower PFO compared to smaller beads [11]. Coating with sulfated alginate on alginate-poly-L-lysine capsules has been reported to reduce the PFO response, resulting in increased function of encapsulated rat islets in diabetic NMRI mice [24]. Previous studies have shown an accentuated PFO response for cell-containing beads compared to empty beads upon xenogeneic transplantation into C57BL/6J mice [16], demonstrating the importance of using materials with minimal PFO before the incorporation of cells. In the current study, the inclusion of islets in the beads did not elicit a similar increase in PFO, likely owing to the use of cells with less phylogenetic difference between the species (rat islets in mice).

In nude mice, the sulfated alginate beads and high G alginate beads sustained islet function and normoglycemia over the 70 days of the study. However, several study outcomes were less promising compared to C57BL/6J mice. Notably, these included reduced body weights for the duration of the study and lower serum C-peptide levels measured at the conclusion of the experiment. The rat islets were encapsulated in two separate rounds, resulting in opaque beads (likely due to precipitation, to be discussed later) for all nude mouse groups and the C57BL/6J mouse groups (IntG and HiG) in the second round of encapsulation. Overall, the nude mice were more prone to health issues, with half of the animals in both groups (SA and HiG) being euthanized or found deceased before the end of the study. Curiously, the bodyweights of the nude mice receiving rat islets in sulfated alginate were declining more rapidly than those receiving rat islets in high G alginate. No causal explanation of the difference in weight was found by thorough necropsies, liver biopsies, or blood samples (not shown).

In the second part of the study, the beads with intermediate G alginate showed similar islet function as the high G alginate beads, both for nude and C57BL/6J mice. Glycemic correction was obtained in the mice for both bead types, with normoglycemia for about 50 days. Oral glucose tolerance tests performed after 82 days revealed glucose-responsive rat islets similar to healthy C57BL/6J mice for both the bead types, indicating at least partial islet function throughout the experiment. However, elevated blood glucose levels after 50 days and low serum C-peptide concentrations measured at the end of the study indicate loss of islet function. High G alginate served as a control both for sulfated alginate in the first round of islet encapsulation and for intermediate G alginate in the second round. The performance of the islets in high G alginate in the second round was substantially diminished in the C57BL/6J mice, suggesting that factors aside from bead composition affected islet function. An important distinction between the two rounds of encapsulation was the presence of beads containing precipitate in the latter. As observed in the microscopy and necropsy images (**Figure 1**), opacity increased to the time of explant, where most beads were entirely white with little to no light permeability. Secondarily, as revealed by live/dead cell staining, the initial islet quality in the second round was slightly lower and more variable. The opaque beads were analyzed using XRD and were found to contain insoluble hydroxyapatite (data not shown) from components within the rat islet culture medium and the gelling solution, with potential assistance from the polymer network [41]. Calcium is known to form precipitates at low concentrations with both carbonate, and phosphate as observed in this study. Barium can also form insoluble precipitates with sulfate, phosphate, and carbonate [42]. The reduced islet function in beads with precipitates could be due to decreased permeability, limiting the transport of nutrients and oxygen to the encapsulated cells or resulting in the accumulation of end products within the beads, or potentially by a direct toxic effect of the precipitates. The encapsulation of cells in mineralized alginate hydrogels has previously been studied; for instance, composite materials of alginate and calcium phosphate are reported to support human mesenchymal stem cell function *in vitro* [43]. However, different morphologies, chemical compositions, and dissolution products of minerals, such as calcium phosphates [44], could potentially interfere with cells. Strategies that could reduce the chance of precipitate formation within alginate beads include more extensive rinsing after culturing in rat islet media before islet encapsulation or employing alternative culture media, with lower concentrations of phosphates, as similar issues have not been observed in our previous experiments with human islets [4], hPSC-derived hepatocytes [16] or mouse myoblasts [45]. A thorough investigation of the beads by light microscopy before transplantation could also help eliminate batches where initial precipitates are observed as having greater opacity (brown discoloration, see **Figure 1B**). Despite precipitates and their potentially detrimental effects on encapsulated islet function, the intermediate G alginate formulation used in this work remains a promising biomaterial for use in cell therapy, seen from the minimal PFO response of empty beads in C57BL/6J mice as well as prolonged diabetic correction in immuno-compromised and immunocompetent mice. Previous studies have demonstrated the therapeutic efficacy of barium-gelled beads formulated with low to intermediate G alginates, providing sustained long-term protection against allorejection in BALB/c and NOD mice [17, 19]. Here, we combine low barium concentrations [46] with intermediate G alginate resulting in stable and biocompatible beads [15] that provides good islet function and immune barrier properties.

## Conclusion

The current study has shown that ∼1 mm-sized beads with either sulfated alginate or intermediate G alginate provided immunoprotection for encapsulated rat pancreatic islets transplanted into immunocompetent mice. Restored glycemic control was achieved in both immunocompetent and immune-compromised diabetic mouse models, establishing the materials’ biocompatibility with functional, glucose-responsive pancreatic islets. The beads with sulfated alginate supported the encapsulated islet function for the study duration (up to 120 days), as seen by the correction of blood glucose and detectable C-peptide levels in serum. The Glucose responsiveness of encapsulated islets was confirmed by oral glucose tolerance tests before the termination of the study, and islets retrieved from immunocompetent mice exhibited high viability. The beads of intermediate G alginate showed positive results in enabling glycemic control for up to 50 days in both mouse models. However, precipitates of hydroxyapatite formed during the encapsulation procedure were found to progress *in vivo*, which potentially contributed to the loss of graft function after 50 days. Both alginate formulations elicited minimal pericapsular fibrotic overgrowth responses in C57BL/6J mice and displayed high bead stability *in vivo* in the long term. Regardless of precipitates, this work demonstrates that both sulfated alginate and intermediate G alginate beads support rat islet function and immune-barrier properties in mice. In conclusion, the alginate beads herein are promising encapsulation materials for use in cell therapy of T1D.

## Credit authorship contribution statement

**Joachim S. Kjesbu**: Conceptualization, Methodology, Validation, Investigation, Resources, Writing – original draft, Writing – review & editing, Visualization. **Abba E. Coron**: Conceptualization, Methodology, Validation, Investigation, Resources, Writing – original draft, Writing – review & editing, Visualization. **Peter Rios**: Conceptualization, Methodology, Validation, Investigation, Resources, Data Curation, Writing – Review & Editing, Supervision, Project Administration. **Douglas Isa**: Validation, Investigation, Data Curation. **Ira Joshi**: Validation, Investigation, Data Curation. **Sofia Ghani**: Validation, Investigation, Data Curation. **Matthew Bochenek**: Methodology, Validation, Investigation, Data Curation. **Anne Mari A. Rokstad**: Conceptualization, Resources, Writing – review & editing, Supervision, **José Oberholzer**: Conceptualization, Methodology, Funding acquisition, Project administration. **Berit L. Strand**: Conceptualization, Methodology, Validation, Writing – review & editing, Supervision, Project administration, Funding acquisition.

## Declaration of Competing Interest

The authors declare that they have no known competing financial interests or personal relationships that could have appeared to influence the work reported in this paper.

## Acknowledgments

We thank professor emeritus Gudmund Skjåk-Bræk, NTNU, for support on the development of sulfated alginates well as on previous work on alginate microspheres. Wenche I. Strand, NTNU, is credited for characterization of alginates using ^1^H-NMR as well as purification of alginates. We thank Jenny Cook, from the Chicago Diabetes Project, for providing excellent administrative support.

## Funding

This work was supported by the Chicago Diabetes Project (www.chicagodiabetesproject.org). The Norwegian University of Science and Technology (NTNU), NTNU Health and Faculty for Natural Science, The Liaison Committee for Education, Research, and Innovation in Central Norway (Regional Health Authority, Samarbeidsorganet) under grant 46056819.

## Data availability

The raw/processed data required to reproduce these findings can be made available upon reasonable request.

## Supplementary data

**Table S1.**
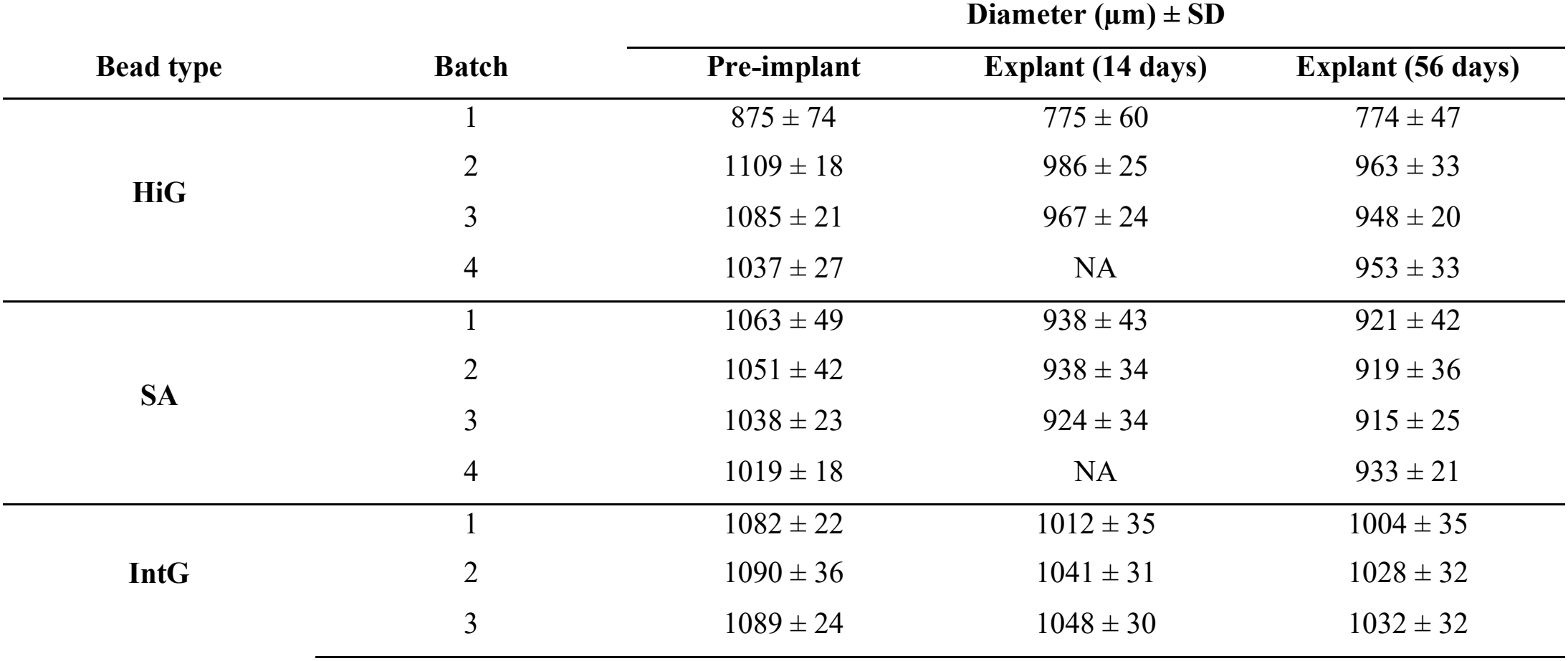
Diameters of empty alginate beads, from separate batches of beads, pre-implantation and upon explantation from C57BL/6J mice (*n* = 4 per batch). Data are given as the mean diameter (µm) of beads (*n* = 30) ± SD. The solution used upon explantation contained 2 mM CaCl_2_.

**Table S2.**
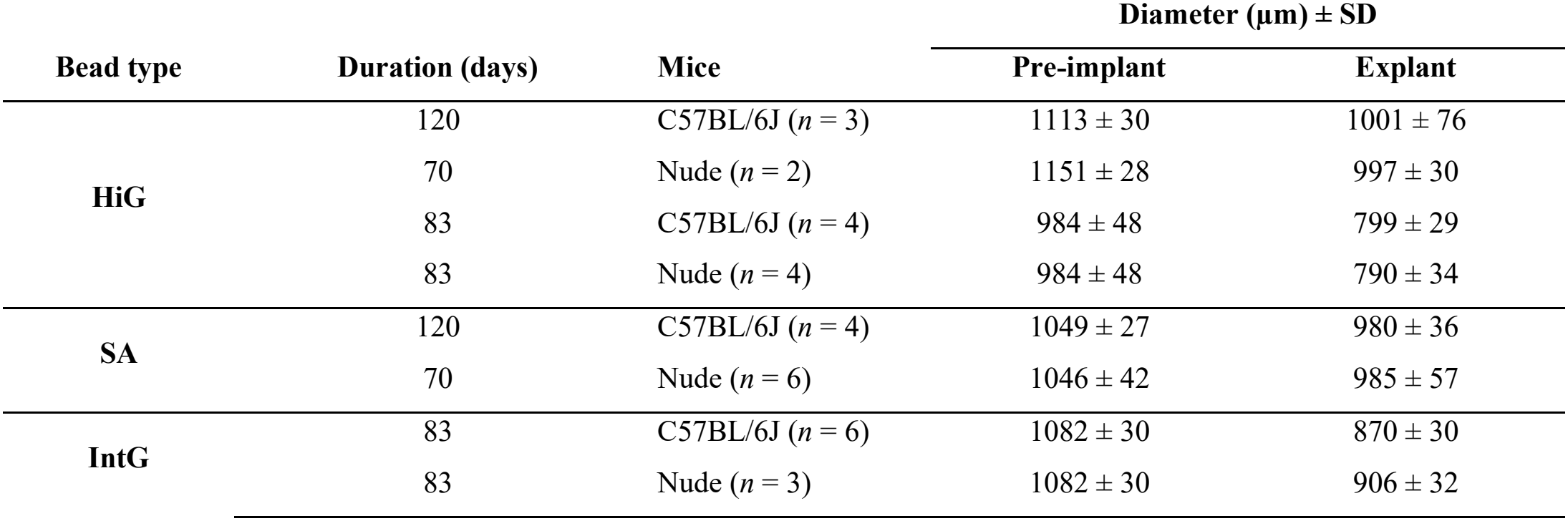
Diameters of alginate beads with encapsulated islets pre-implantation and after explantation from C57BL/6J and nude mice. Diameters of beads (*n* = 30) were evaluated for each mouse and given as the mean ± SD. The solution used upon explantation contained 2 mM CaCl_2_, except for all beads retrieved at 83 days where 10 mM CaCl_2_ was used.

**Figure S1.**
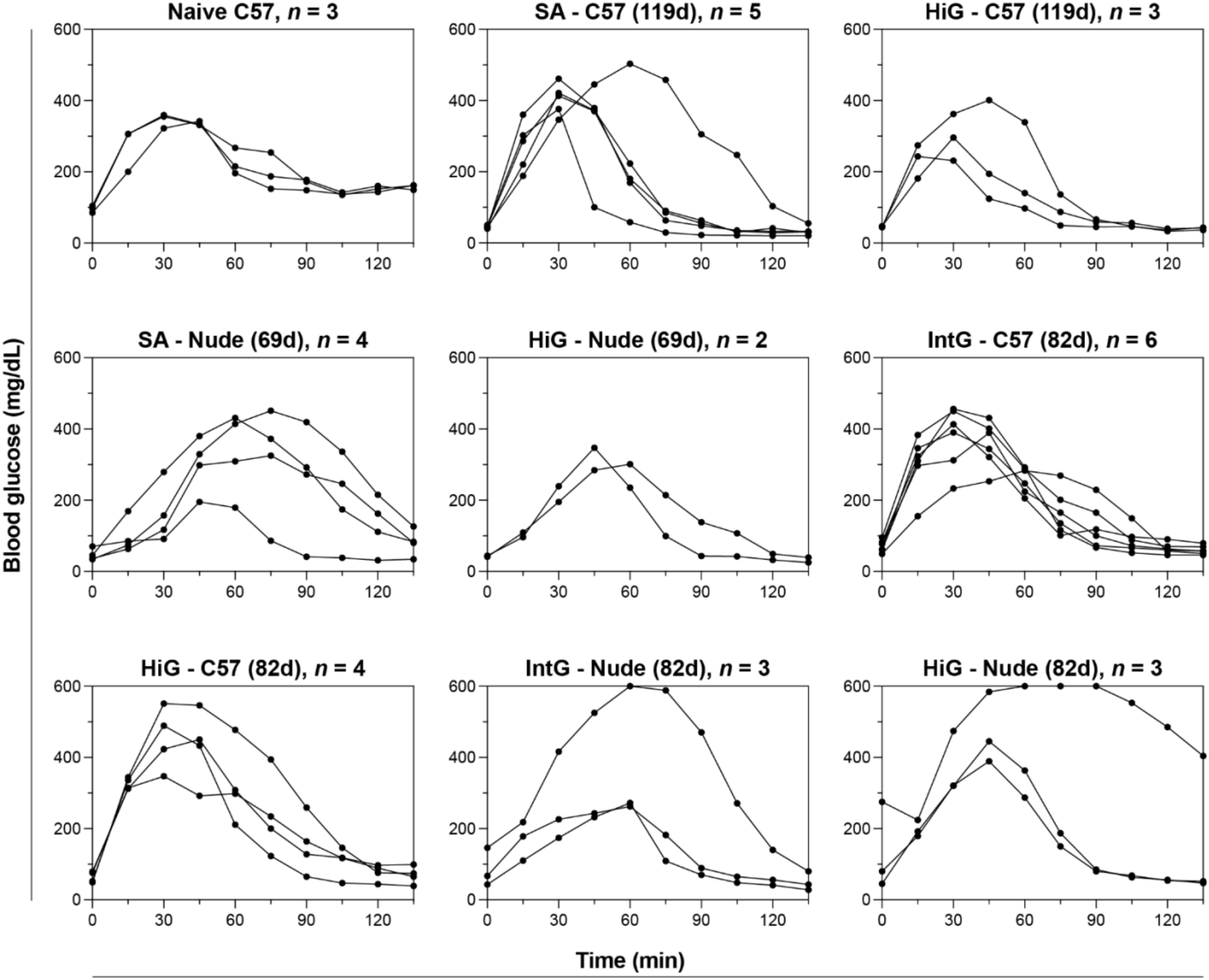
Oral glucose tolerance test (OGTT) of streptozotocin-induced diabetic C57BL/6J and nude mice with encapsulated rat islets in HiG, SA, and IntG beads, showing measurements from individual mice. The details are indicated in the figure, including the number of mice (*n*) for each condition and the retrieval time in days (d).

**Table S3.**
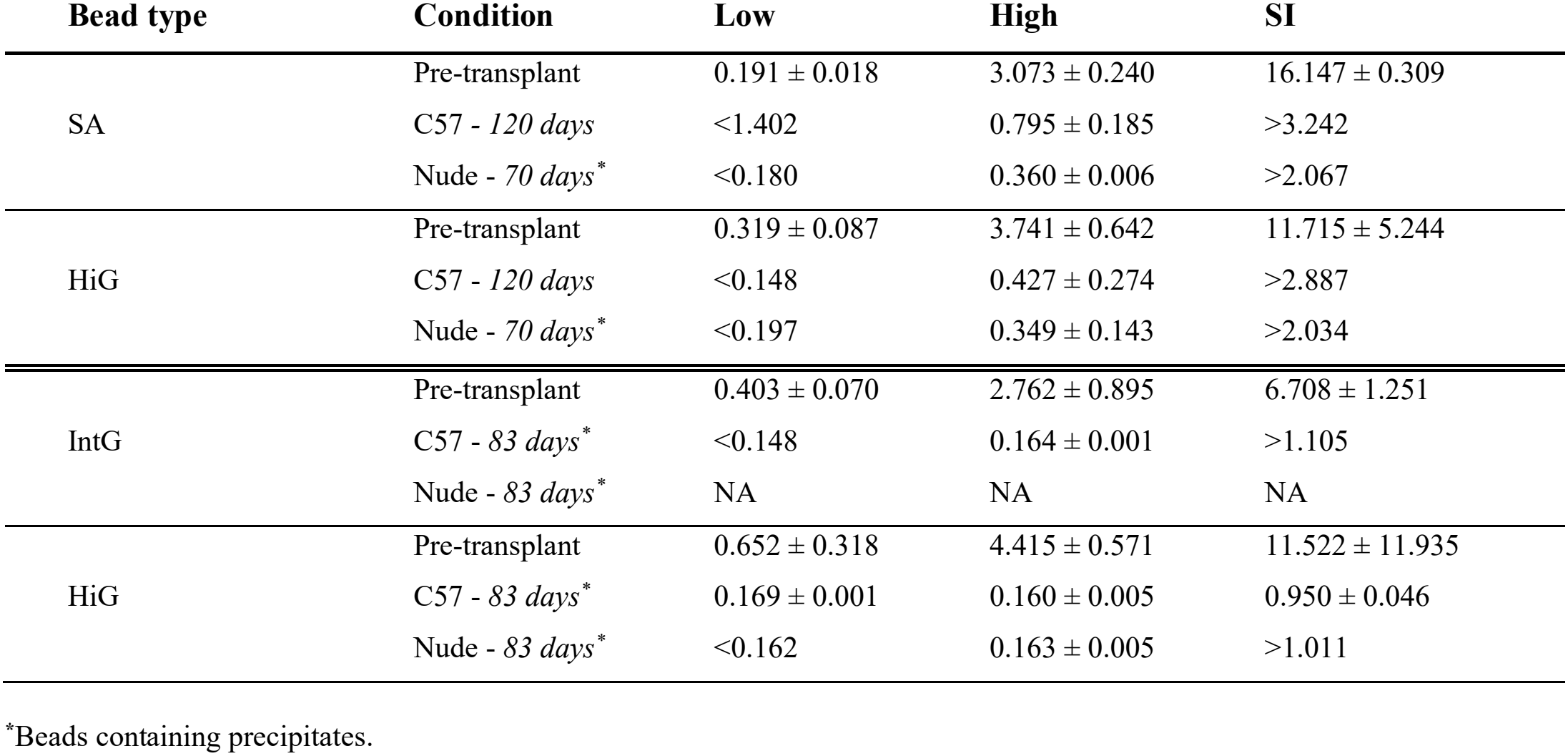
Glucose stimulated insulin secretion (GSIS) assay on encapsulated rat islets. Incubation of encapsulated islets was performed in low (2 mM) and high (20 mM) glucose concentrations and rat insulin was quantified using ELISA. Pre-transplant GSIS was performed using ten handpicked islets per measurement (*n* = 3), and retrieval GSI was performed using 30 beads per measurement (*n* = 3) as islets could not be observed due to precipitates inside the beads. Low-dose measurement values < 0.148 were included where applicable, resulting in “larger than” estimations for corresponding stimulation indices (SI).

| **Bead type** | **Condition** | **Low** | **High** | **SI** |
|---|---|---|---|---|
| SA | Pre-transplant | 0.191 ± 0.018 | 3.073 ± 0.240 | 16.147 ± 0.309 |
|  | C57 *- 120 days* | <1.402 | 0.795 ± 0.185 | >3.242 |
|  | Nude - *70 days*<sup>\*</sup> | <0.180 | 0.360 ± 0.006 | >2.067 |
| HiG | Pre-transplant | 0.319 ± 0.087 | 3.741 ± 0.642 | 11.715 ± 5.244 |
|  | C57 - *120 days* | <0.148 | 0.427 ± 0.274 | >2.887 |
|  | Nude - *70 days*<sup>\*</sup> | <0.197 | 0.349 ± 0.143 | >2.034 |
| IntG | Pre-transplant | 0.403 ± 0.070 | 2.762 ± 0.895 | 6.708 ± 1.251 |
|  | C57 - *83 days*<sup>\*</sup> | <0.148 | 0.164 ± 0.001 | >1.105 |
|  | Nude - *83 days*<sup>\*</sup> | NA | NA | NA |
| HiG | Pre-transplant | 0.652 ± 0.318 | 4.415 ± 0.571 | 11.522 ± 11.935 |
|  | C57 - *83 days*<sup>\*</sup> | 0.169 ± 0.001 | 0.160 ± 0.005 | 0.950 ± 0.046 |
|  | Nude - *83 days*<sup>\*</sup> | <0.162 | 0.163 ± 0.005 | >1.011 |

<sup>\*</sup>Beads containing precipitates.

