## Supplementary material for "Function of encapsulated rat islets in sulfated and intermediate G alginate in diabetic immunocompetent and immunodeficient mice"

### Supplementary data

**Table S1.** Diameters of empty alginate beads, from separate batches of beads, pre-implantation and upon explantation from C57BL/6J mice ($n$ = 4 per batch). Data are given as the mean diameter (µm) of beads ($n$ = 30) ± SD. The solution used upon explantation contained 2 mM $CaCl_2$.

| | | **Diameter (µm) ± SD** | | |
| --- | --- | --- | --- | --- |
| **Bead type** | **Batch** | **Pre-implant** | **Explant (14 days)** | **Explant (56 days)** |
| **HiG** | 1 | 875 ± 74 | 775 ± 60 | 774 ± 47 |
| | 2 | 1109 ± 18 | 986 ± 25 | 963 ± 33 |
| | 3 | 1085 ± 21 | 967 ± 24 | 948 ± 20 |
| | 4 | 1037 ± 27 | NA | 953 ± 33 |
| **SA** | 1 | 1063 ± 49 | 938 ± 43 | 921 ± 42 |
| | 2 | 1051 ± 42 | 938 ± 34 | 919 ± 36 |
| | 3 | 1038 ± 23 | 924 ± 34 | 915 ± 25 |
| | 4 | 1019 ± 18 | NA | 933 ± 21 |
| **IntG** | 1 | 1082 ± 22 | 1012 ± 35 | 1004 ± 35 |
| | 2 | 1090 ± 36 | 1041 ± 31 | 1028 ± 32 |
| | 3 | 1089 ± 24 | 1048 ± 30 | 1032 ± 32 |

**Table S2.** Diameters of alginate beads with encapsulated islets pre-implantation and after explantation from C57BL/6J and nude mice. Diameters of beads ($n$ = 30) were evaluated for each mouse and given as the mean ± SD. The solution used upon explantation contained 2 mM $CaCl_2$, except for all beads retrieved at 83 days where 10 mM $CaCl_2$ was used.

| | | | **Diameter (µm) ± SD** | |
| --- | --- | --- | --- | --- |
| **Bead type** | **Duration (days)** | **Mice** | **Pre-implant** | **Explant** |
| **HiG** | 120 | C57BL/6J ($n$ = 3) | 1113 ± 30 | 1001 ± 76 |
| | 70 | Nude ($n$ = 2) | 1151 ± 28 | 997 ± 30 |
| | 83 | C57BL/6J ($n$ = 4) | 984 ± 48 | 799 ± 29 |
| | 83 | Nude ($n$ = 4) | 984 ± 48 | 790 ± 34 |
| **SA** | 120 | C57BL/6J ($n$ = 4) | 1049 ± 27 | 980 ± 36 |
| | 70 | Nude ($n$ = 6) | 1046 ± 42 | 985 ± 57 |
| **IntG** | 83 | C57BL/6J ($n$ = 6) | 1082 ± 30 | 870 ± 30 |
| | 83 | Nude ($n$ = 3) | 1082 ± 30 | 906 ± 32 |

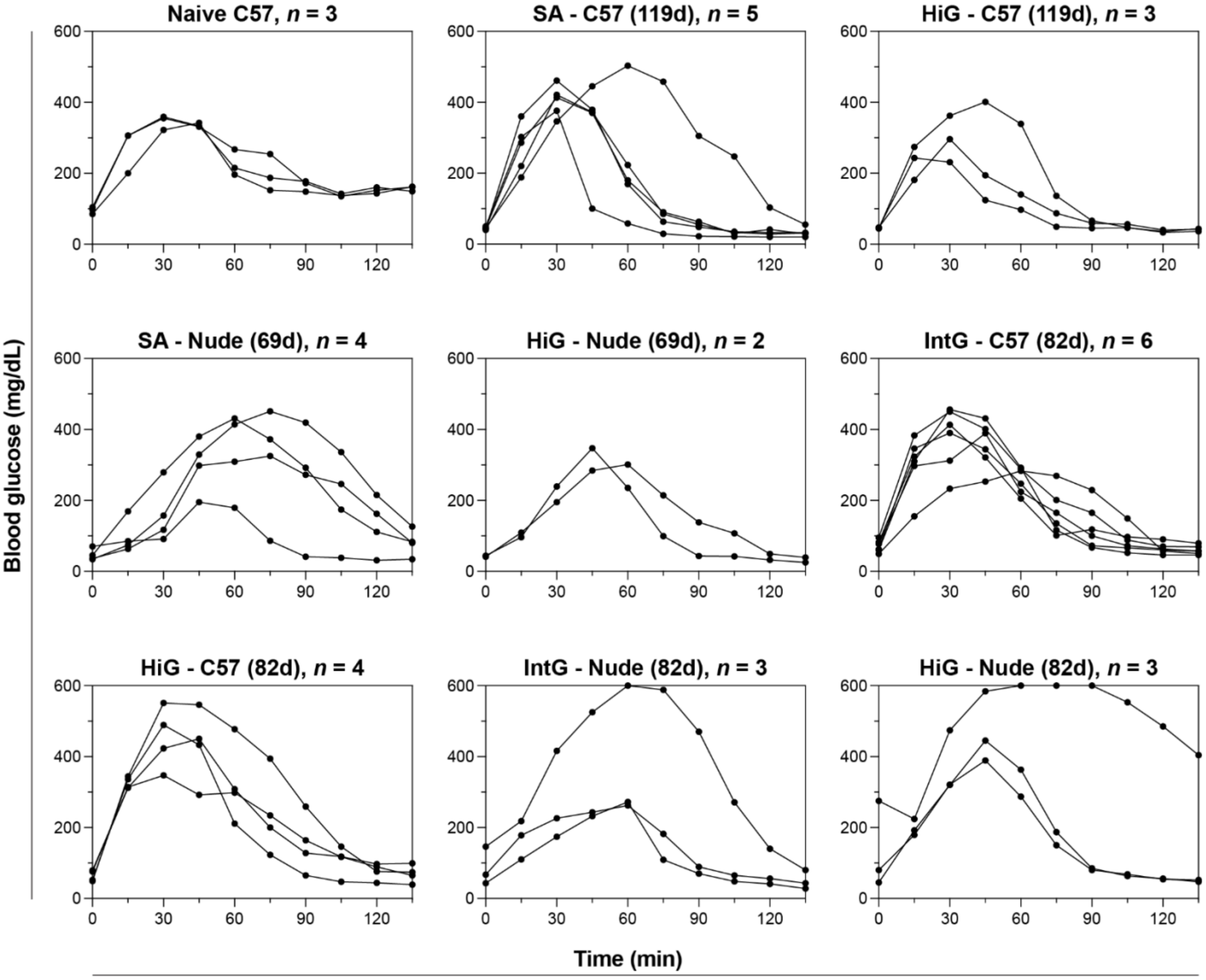


**Figure S1**. Oral glucose tolerance test (OGTT) of streptozotocin-induced diabetic C57BL/6J and nude mice with encapsulated rat islets in HiG, SA, and IntG beads, showing measurements from individual mice. The details are indicated in the figure, including the number of mice (*n*) for each condition and the retrieval time in days (d).

**Table S3.** Glucose stimulated insulin secretion (GSIS) assay on encapsulated rat islets. Incubation of encapsulated islets was performed in low (2 mM) and high (20 mM) glucose concentrations and rat insulin was quantified using ELISA. Pre-transplant GSIS was performed using ten handpicked islets per measurement ($n = 3$), and retrieval GSI was performed using 30 beads per measurement ($n = 3$) as islets could not be observed due to precipitates inside the beads. Low-dose measurement values < 0.148 were included where applicable, resulting in “larger than” estimations for corresponding stimulation indices (SI).

| Bead type | Condition | Low | High | SI |
| --- | --- | --- | --- | --- |
| | Pre-transplant | 0.191 ± 0.018 | 3.073 ± 0.240 | 16.147 ± 0.309 |
| SA | C57 - *120 days* | <1.402 | 0.795 ± 0.185 | >3.242 |
| | Nude - *70 days** | <0.180 | 0.360 ± 0.006 | >2.067 |
| | Pre-transplant | 0.319 ± 0.087 | 3.741 ± 0.642 | 11.715 ± 5.244 |
| HiG | C57 - *120 days* | <0.148 | 0.427 ± 0.274 | >2.887 |
| | Nude - *70 days** | <0.197 | 0.349 ± 0.143 | >2.034 |
| | Pre-transplant | 0.403 ± 0.070 | 2.762 ± 0.895 | 6.708 ± 1.251 |
| IntG | C57 - *83 days** | <0.148 | 0.164 ± 0.001 | >1.105 |
| | Nude - *83 days** | NA | NA | NA |
| | Pre-transplant | 0.652 ± 0.318 | 4.415 ± 0.571 | 11.522 ± 11.935 |
| HiG | C57 - *83 days** | 0.169 ± 0.001 | 0.160 ± 0.005 | 0.950 ± 0.046 |
| | Nude - *83 days** | <0.162 | 0.163 ± 0.005 | >1.011 |

*Beads containing precipitates.
